# A chytrid fungus crawls using conserved actomyosin mechanisms and centriole-defined polarity

**DOI:** 10.64898/2026.12.15.774308

**Authors:** Stephanie M. Brody, Erik Kalinka, Lillian K. Fritz-Laylin

**Affiliations:** Department of Biology, University of Massachusetts, Amherst, MA 01003; HHMI and the Department of Biology, University of Massachusetts, Amherst, MA 01003

## Abstract

Swimming and crawling motility are widespread across the eukaryotic tree. While crawling motility is dependent on dynamic cell shape changes, the cellular architecture typically associated with swimming motility imposes structural constraints that are conceptually incompatible with crawling. Here we use zoospores of the chytrid fungus *Batrachochytrium dendrobatidis* (*Bd*) as a model for a cell type that can both swim and crawl. We show that *Bd* zoospore crawling relies on Arp2/3 complex-mediated pseudopod formation and myosin II-dependent cortical contraction and retrograde flow. These mechanisms are conserved in animals and amoebae, consistent with an amoeboflagellate fungal ancestor. Although we show that directional crawling is independent of dynamic cytoplasmic microtubule networks, zoospores that lose their flagellar apparatus, specifically their centriole, are unable to maintain polarity and directional crawling, suggesting that the mechanisms that govern swimming and amoeboid polarity are mechanistically intertwined in amoeboflagellates.

## INTRODUCTION

Two primary types of cell motility—swimming and crawling—are widespread across the eukaryotic tree (Fritz-Laylin, 2020). Cells like human sperm and *Chlamydomonas* quickly swim through fluids with one or more whip-like flagella while maintaining a defined cell shape and polarity, which is often defined by flagellar location (Brunet and Booth, 2023). Other cells, including epithelial cells, white blood cells and amoebae, crawl across solid surfaces and move through complex 3D environments using actin networks that dynamically polarize the cell and drive movement (Abercrombie, 1997). Still other cells known as “amoeboflagellates” are capable of both swimming and crawling (Fulton, 1970; Diggins and Dove, 1987; Brunet *et al*., 2021). How the cytoskeleton can meet the requirements for two fundamentally different forms of locomotion remains unclear.

A common way amoeboflagellates avoid potential conflicts between motility mechanisms is by transforming between distinct cell types that are specialized for either swimming or crawling (Fulton, 1970; Yuyama, 1972). For example, while *Naegleria* is typically an amoeba that lacks microtubules and crawls (Velle and Fritz-Laylin, 2020), when stressed it transcribes, translates, and assembles *de novo* the flagellar machinery and a cortical microtubule array that rigidifies its flagellate cell shape (Fulton, 1977; Walsh, 2007; Fritz-Laylin and Cande, 2010; Kennard *et al*., 2025). Similarly, choanoflagellates are typically found in the water column as flagellates, but under confinement rapidly retract their flagellum, disassemble their microtubule cortex and transition to an amoeboid state; when confinement is released, cells slowly revert back to flagellate morphology (Brunet *et al*., 2021; Freire-Delgado *et al*., 2026). Although these systems teach us much about how cells can transition between swimming and crawling, to understand how both mechanisms may be overlaid, we need a system capable of employing both concurrently.

To address this question, we use the “frog-killing” chytrid fungus *Batrachochytrium dendrobatidis* (*Bd*), that has a cell type called a zoospore that stably retains the flagellar machinery required for swimming while it crawls across surfaces using dynamic protrusions (**Figure 1A**) (Fritz-Laylin *et al*., 2017). While flagellar machinery—including microtubule-based axoneme and the basal body (centriole) from which it extends (Carvalho-Santos *et al*., 2011)—is widely conserved among eukaryotes including *Bd*, crawling motility can be driven by a wide variety of mechanisms. The most studied forms of crawling motility are those of animal cells, the sister group to fungi, many of which crawl using mechanisms driven by actin polymerization and myosin II contractility. Although chytrid fungi diverged early in fungal evolution and retain several key motility-associated genes that were lost in other fungal lineages (Fritz-Laylin *et al*., 2017; Spatafora *et al*., 2017), fungi diverged from animals over a billion years ago (Chang *et al*., 2015) and we cannot assume mechanisms of motility in animals will directly map onto fungal motility. Therefore, the cellular mechanisms that drive crawling motility in chytrid zoospores—much less how these mechanisms integrate with the machinery supporting flagellar motility—are not well understood.

**Figure 1:**
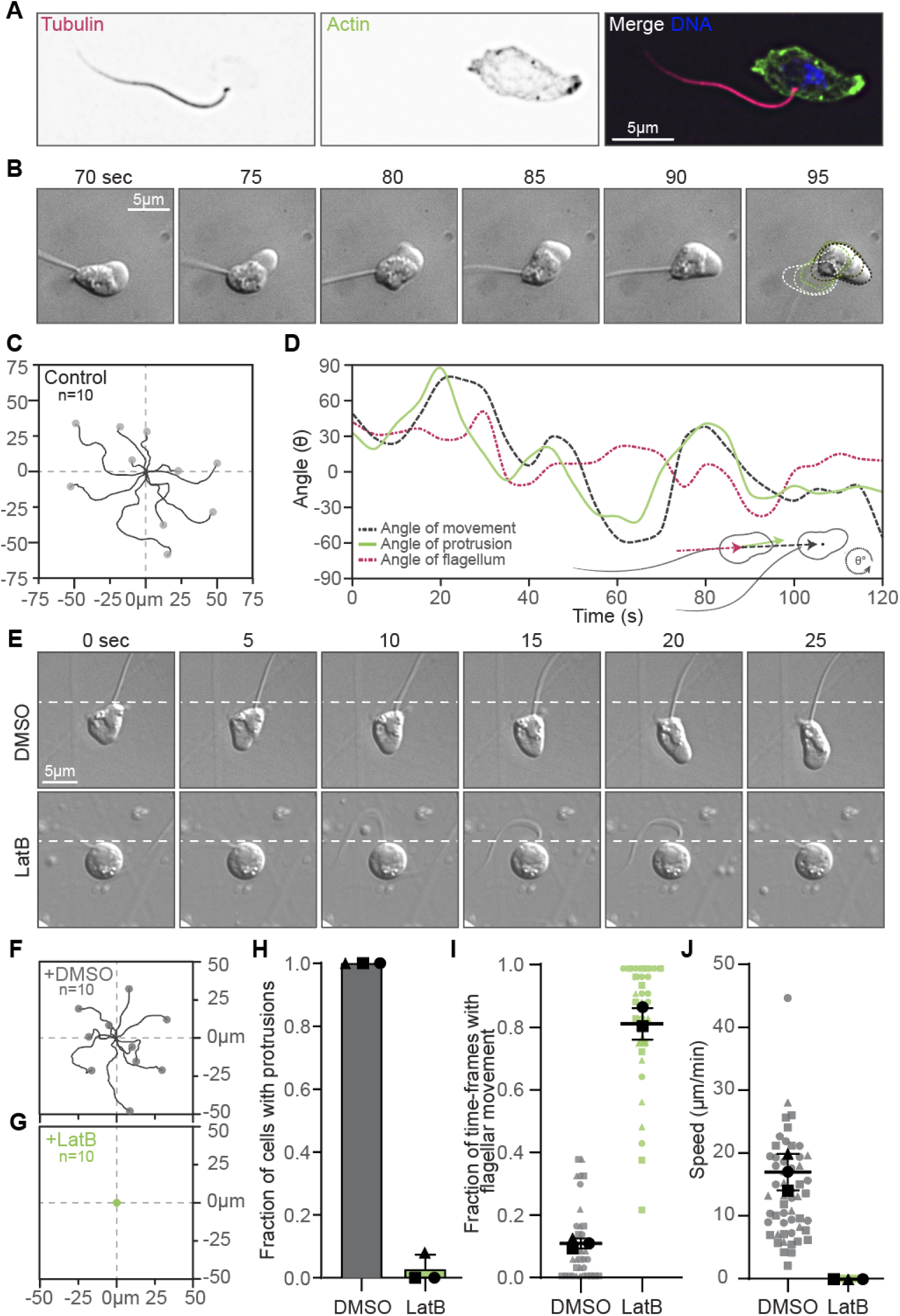
*Bd* zoospores crawl using actin-dependent protrusions (and not flagellar activity): **(A)** *Bd* zoospores immobilized on Conconavalin A-coated glass surface, fixed and stained for tubulin (tubulin tracker, pink), actin (phalloidin, green) and DNA (DAPI, blue). **(B)** Time series of a zoospore crawling in 2 μm confinement. Dotted cell outlines highlight movement of the cell over time. **(C)** Cells were tracked manually in ImageJ and displayed as a spaghetti plot showing tracks of 10 zoospores crawling for 3 minutes, with t=0 at (0,0 μm). Only obviously migrating zoospores were tracked. **(D)** Graph showing the angle of movement, angle of protrusion and angle at which the flagellum exits the cell body of a single zoospore shown in panel B over time. **(E)** Time series of zoospores under 2 μm confinement, treated with 0.2% DMSO carrier control or 1 μM LatB. **(F, G)** Spaghetti plot showing tracks of zoospores treated with either 0.2% DMSO or 1 μM LatB crawling for 3 minutes, 10 cells are shown for each condition. **(H)** Fraction of zoospore observed to form a protrusion during a 3 minute observation period. **(I)** Flagellar activity as approximated by counting the fraction of frames with visible movement of the flagellum over a 3 minute period with images acquired every 5 secondsCr. **(J)** Mean speeds of zoospores under 2 μm confinement over 3 minutes. In all graphs, error bars represent standard error of the mean of N=3 biological replicates with n > 13 zoospores per replicate.

Here we show that although *Bd* zoospores retain their flagellum while crawling, it does not contribute to propulsion. Instead, we show that *Bd* crawling is driven by using actin- and myosin II-dependent mechanisms similar to those used by amoebae and animal cells, consistent with the notion of an amoeboflagellate fungal ancestor. We demonstrate that polarity of crawling zoospores is independent of cytoplasmic microtubule networks and instead relies on positioning of the flagellar apparatus and basal body. These data reveal mechanistic crosstalk between the actin-dependent crawling mechanisms and flagellar machinery in *Bd*, suggesting that the function, and perhaps the evolution, of these two motility systems are interwoven.

## RESULTS

### *Bd* zoospores crawl using actin-dependent protrusions (and not flagellar activity)

To determine the mechanisms used by *Batrachochytrium dendrobatidis* (*Bd*) cells to crawl, we induced migration by confining zoospores between two surfaces using a dynamic confiner that allows us to image cells before and during confinement. To determine an appropriate confinement height, we measured the height of cells immobilized on glass and found the thickest part of the cell body averages 2.72 ± 0.19 µm while the pseudopod averages 1.50 ± 0.14 µm (**Figure S1A and S1B**). We therefore confined *Bd* zoospores using 2 μm spacing pillars and found that they immediately ceased swimming, formed protrusions, and began to crawl (**Figure 1B; Video 1**). The paths the cells took meandered, and their protrusions extended in the direction of movement (**Figure 1C and 1D**), a relationship suggestive of the actin-dependent mechanisms that drive amoeboid motility in cells like *Dictyostelium* and neutrophils (Lämmermann *et al*., 2008; Fritz-Laylin and Titus, 2023). However, unlike *Dicytostelium* and neutrophils, zoospores have a flagellum at the rear of the cell that could contribute propulsion during crawling as well as swimming (**Figure 1D**).

To determine whether the leading edge protrusions or trailing edge flagella contribute force to forward migration, we decoupled protrusion formation and flagellar beating by treating cells with the actin-depolymerizing drug latruculinB (LatB) prior to confinement (**Figure 1E-G; Video 2**). All DMSO-treated control cells formed dynamic protrusion and crawled at 14.0 ± 1.5 µm/min (**Figure 1J**) while their flagellum remained primarily still, showing visible activity in only 10.5 ± 0.9% of imaged frames (**Figures 1H and 1I**). In contrast, almost no cells treated with LatB formed dynamic protrusions (2.7 ± 2.7%; **Figure 1H**)—confirming previous assertions that these protrusions are actin-dependent structures (Fritz-Laylin *et al*., 2017)—while their flagella continued to beat regularly in 81.8 ± 0.3% of imaged frames (**Figure 1I**). Despite having flagella that beat more frequently than control cells, LatB-treated cells did not move (**Figure 1J**). Together, these data indicate that zoospore crawling is driven by dynamic, actin-dependent protrusion formation rather than flagellar beating.

### *Bd* crawling motility requires Arp2/3-nucleated branched actin networks and myosin II contractility

Actin-based motility can be driven by one of several distinct mechanisms 1) pseudopod-driven motility, which is driven by polymerization of dense actin networks filled protrusions 2) bleb-based motility, where the plasma membrane delaminates from the underlying actin cortex and rapidly swells outward to create an actin-devoid protrusion (Paluch and Raz, 2013) and 3) “gliding” motility, which involves locomotion powered by molecular motors without cell shape change (Heintzelman, 2006; Freire-Delgado and Brunet, 2025). We have previously shown that *Bd* crawls using dynamic protrusions that are filled with dense actin networks consistent with pseudopod-based motility (**Figure 2A**) (Kalinka *et al*., 2024). The pseudopod-driven cell migration of animals and amoebae—sister lineages to fungi (Cavalier-Smith, 2002)—is powered by two systems that work in tandem: Arp2/3-mediated branched actin network assembly that pushes outward against the plasma membrane at the cell front, and myosin II contractility at the back that facilitates rear retraction and de-adhesion from the substrate (Lauffenburger and Horwitz, 1996). While these mechanisms are well defined in animal and amoeba lineages, they have not been shown to function similarly in fungi. To assess the contributions of each mechanism to *Bd* zoospore migration, we incubated cells with pharmacological inhibitors targeting each component before tracking individual crawling cells (**Figure 2A-F; Video 3**). Treatment of cells with the Arp2/3 inhibitor CK-666 largely inhibited protrusion formation and productive migration; only 16.8 ± 8.6% of CK-666-treated cells formed protrusions and even fewer cells showed productive migration with an average speed of only 0.57 ± 0.57 µm/min, compared to DMSO-treated control cells crawling with an average speed of 14.0 ± 1.4 µm/min (**Figure 2G and 2I**). We also observed that although treatment with CK-666 resulted in a minor subset of zoospores forming blebs, these cells were not motile (Video 4) suggesting that productive blebbing motility cannot be induced by CK-666 treatment, as occurs in some animal and amoeba cells (Bergert *et al*., 2012; Liu *et al*., 2015).

**Figure 2:**
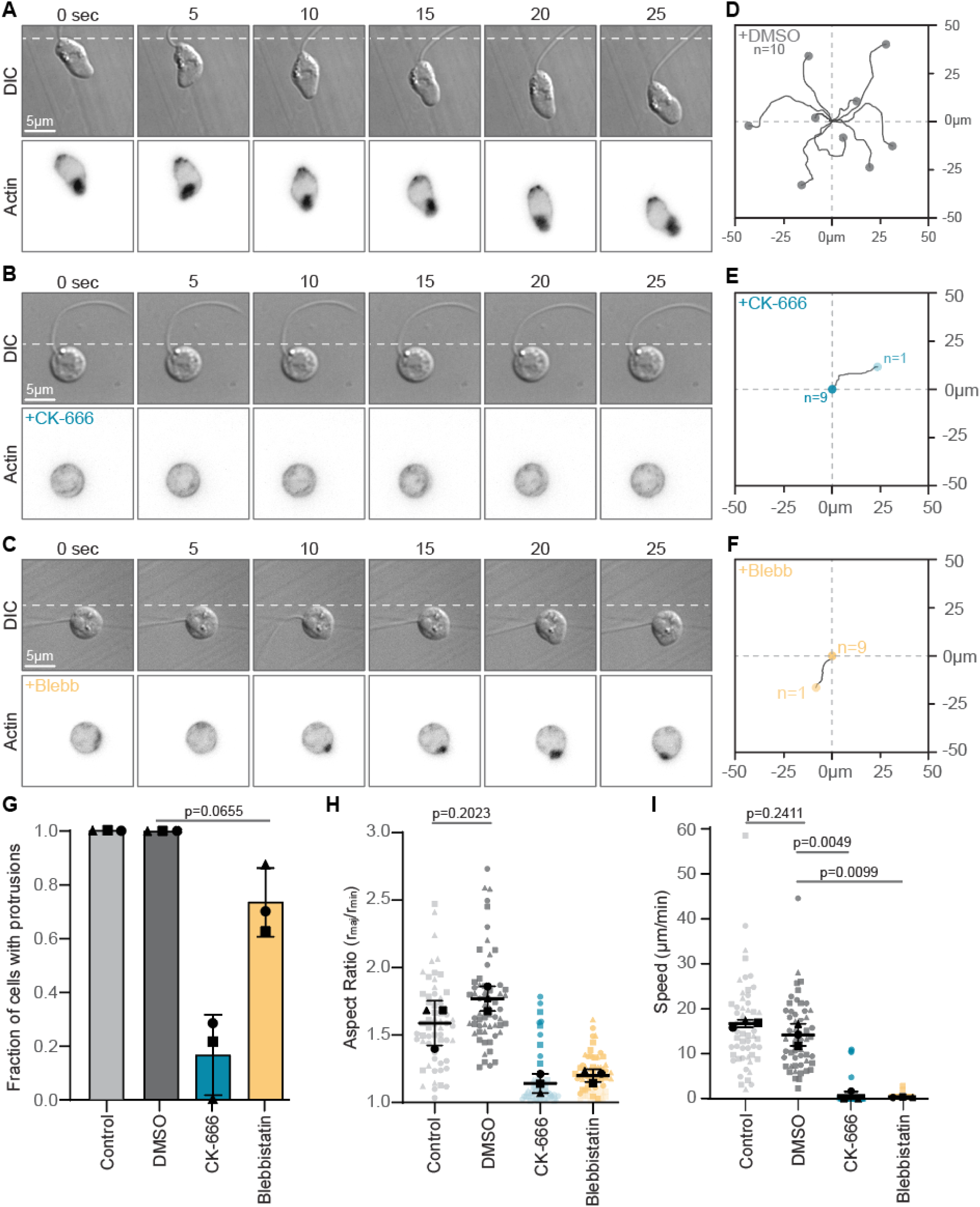
*Bd* crawling motility requires both Arp2/3-nucleated branched actin networks and myosin II contractility. **(A-C)** Time series of zoospores expressing LifeAct-mRuby3 under 2 μm confinement, treated with control, 100 μM CK-666 or 100 μM *para*-amino-Blebbistatin (Blebb). **(D-F)** Spaghetti plots showing tracks of wild type zoospores treated with either 0.2% DMSO, 100 μM CK-666 or 100 μM *para*-amino-Blebbistatin (Blebb) crawling for 3 minutes, 10 cells are shown for each condition. **(G)** Fraction of zoospore observed to form a protrusion during a 3 minute observation period. **(H)** Aspect ratio of cells as measured by the ratio of the length of the major axis (r_major_) to the length of the minor axis (r_minor_). The darker colored data points in the CK-666 and *para*-amino-Blebbistatin treatments represent zoospores that were counted as having protrusions in panel G. **(I)** Mean crawling speed of control and drug treated zoospores in confinement. 0.2% DMSO treatment data are the same as shown in Figure 1. In all graphs, error bars represent standard error of the mean of N=3 biological replicates with n > 13 zoospores per replicate; p-values were calculated by Welch’s unpaired t-tests.

To understand the contribution of *Bd* myosin II to migration, we treated cells with *para*-amino-Blebbistatin, which inhibits myosin II ATPase activity required for actomyosin cortical contraction (Kovács *et al*., 2004; Várkuti *et al*., 2016). Similar to control DMSO-treated cells, 73.2 ± 7.2% of blebbistatin-treated cells still formed actin-rich protrusions (**Figure 2G**). However, blebbistatin-treated cells appeared smaller and rounder with an aspect ratio of 1.20 ± 0.03 compared to DMSO-treated cells with an aspect ratio of 1.77 ± 0.05, suggesting that even though cells could form pseudopods, the pseudopods were significantly less elongated and smaller compared to DMSO-treated cells (**Figure 2H**). Furthermore, despite retaining the ability to form pseudopods, blebbistatin-treated cells could not robustly crawl (**Figure 2I**). In combination with the CK-666 data, this blebbistatin data reveals that both branched-actin pseudopod formation *and* myosin II contractility are necessary for robust pseudopod extension and cell migration in *Bd* zoospores.

### *Bd* myosin II binds to the actin cortex and is involved in generating retrograde flow in crawling cells

Although myosin II contributes to cell migration of amoeba and animal cells by binding and contracting the actin cortex and leading edge, commonly studied fungi lack an actin cortex; instead fungal myosin II localizes to contractile rings and septae (Song *et al*., 2013; Okada *et al*., 2019). To explore whether myosin II in *Bd* functions similarly to myosin II in crawling amoeba and animal cells, we stained fixed cells expressing *Bd* myosin II heavy chain or GAPDH tagged with mRuby3 with phalloidin (**Figure 3A**). Compared to the cytoplasmic localization of GAPDH-mRuby3, myosin II-mRuby3 localized to the actin cortex, similar to other crawling cell types (**Figure 3A**). We also observe myosin II localization in the pseudopod, resembling some myosin II isoforms that localize to the leading edge in animals and amoebae (Steimle *et al*., 2001; Peng *et al*., 2022; Wang *et al*., 2022).

**Figure 3:**
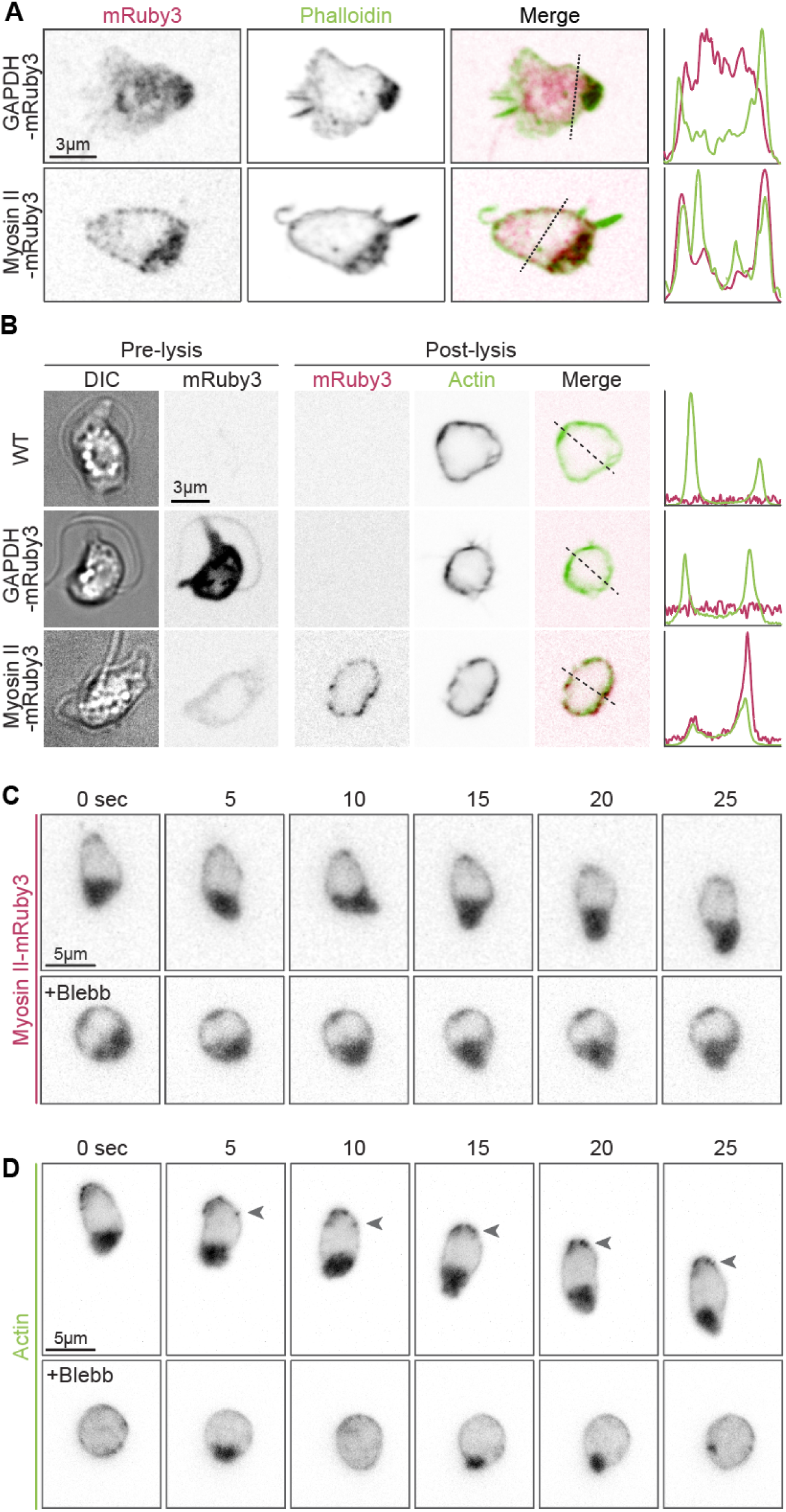
*Bd* myosin II binds to the actin cytoskeleton and is required for actin retrograde flow. **(A)** Bd zoospores expressing Myosin II-mRuby3 or GAPDH-mRuby immobilized on Conconavalin A-coated glass surface, fixed and stained for actin (phalloidin, green). Fluorescence linescans show co-localization of Myosin II, but not GAPDH with the actin cortex. **(B)** Representative images of WT, cytoplasmic GAPDH-mRuby3-expressing and myosin II-mRuby3-expressing zoospores before lysis and after lysis with the addition of phalloidin to highlight the remaining actin networks. Line scans show normalized fluorescence intensities across the actin cortices after lysis. **(C)** Time series of zoospores expressing Myosin II-mRuby3 in confinement with or without blebbistatin treatment. **(D)** Time series of zoospores expressing LifeAct-mRuby3 with or without blebbistatin treatment. Arrows track actin fiducial markers undergoing retrograde flow along the edge of the cell.

To confirm that *Bd* myosin II-mRuby actively binds to actin, we lysed zoospores in Triton X-100 to remove the unbound cellular components then stabilized actin networks with fluorescently labelled phalloidin to visualize the actin cortex and its bound proteins (Yumura, 1991; Guest *et al*., 2025). Using this approach to visualize actin-bound GAPDH-mRuby3, which is localized to the cytoplasm and subcellular compartments (Brody *et al*., 2025), resulted in a complete loss of mRuby3 fluorescent signal, confirming that GAPDH-mRuby3 is not associated with the actin cortex. In contrast, myosin II-mRuby3 fluorescent signal remains co-localized with the actin cortex (**Figure 3B**), confirming that *Bd* myosin II is bound to the actin cortex in zoospores. However, because this method does not preserve actin-rich protrusions, we could not confirm if myosin II was also stably bound to pseudopod actin networks.

Having verified that *Bd* myosin II binds the actin cortex, we explored its role in migrating zoospores. In addition to its localization to pseudopods and to the actin cortex, we observed enrichment in the trailing edge (**Figure 3C**), similar to myosin II accumulation at the rear of migrating animal and amoeba cells where it facilitates front-to-rear contractility gradients. We know that blebbistatin-treated zoospores display defects in motility, but interpreting these results requires understanding the mechanism of action—which is known to vary depending on cell line and state. For example, treating vegetative *Dictyostelium* or fibroblasts with blebbistatin results in loss of myosin II from the actin cortex (Shu *et al*., 2005; Shutova *et al*., 2012) whereas treatment of epithelial cells with blebbistatin but does not inhibit myosin II cortical localization, but does inhibit network contractility (Guha *et al*., 2005; Yamamoto *et al*., 2025). We therefore used our fluorescently tagged myosin II line to test the effects of blebbistatin on myosin II localization in *Bd* zoospores; we treated cells with blebbistatin and observed that crawling cells retained their myosin II cortical localization (**Figure 3C; Video 5**), suggesting that while blebbistatin inhibits myosin II contraction, it does not inhibit filament formation or localization in *Bd* zoospores.

An important function of myosin II cortical localization and contraction in cell migration is the generation of retrograde flow that promotes actin turnover and recycling of actin (Murthy and Wadsworth, 2005; Li *et al*., 2010; Yao *et al*., 2023). To check if *Bd* zoospores generated myosin II-dependent retrograde flow, we compared the movement of actin fiducial marks in zoospores treated with or without blebbistatin (**Figure 3D**). In control-treated cells, actin fiducial marks move along the cortex and accumulate in the rear of the cell, consistent with actin retrograde flow. In blebbistatin-treated cells, actin fiducial marks do not run along the cortex. These cells also lack an asymmetric accumulation of actin. Given that myosin II-mediated actin turnover is a major source of actin monomers for protrusion-based motility (Guha *et al*., 2005; Wilson *et al*., 2010; Raz-Ben Aroush *et al*., 2017), decreased actin turnover could explain decreased motility and pseudopod size of blebbistatin-treated cells. Collectively, these data suggest myosin II cortical localization alone is not sufficient to support zoospore migration; contraction is also needed to promote retrograde flow and drive motility.

### *Bd* zoospores crawl persistently without dynamic microtubule networks

To sustain directional migration, cells must establish and maintain front-back polarity. To this end, many crawling cells polymerize microtubules along the front-back axis, where they help to enforce the direction of locomotion through structural reinforcement of the leading edge or through crosstalk with actomyosin networks (Yoshioka *et al*., 2011; Yoo *et al*., 2012; Zhang *et al*., 2014). Although cytoplasmic microtubules have not previously been observed in *Bd*, they have been identified in other chytrid species (Barron and Hill, 1974; Manier, 1977; Barr, 1984). To explore whether microtubules may be involved in establishing and maintaining polarity during *Bd* crawling motility, we first visualized microtubules in stationary zoospores by staining them with tubulin tracker and antibodies to α-tubulin and acetylated α-tubulin (**Figure 4A**). While these approaches highlighted the flagellar apparatus and an associated structure resembling a microtubule root (Longcore *et al*., 1999; Berger *et al*., 2005), they did not reveal any additional cytoplasmic microtubules. Because changes in 3D environments are known to affect cytoskeleton organization (Schmidt and Stehbens, 2024), we also imaged tubulin networks in mRuby3-α-tubulin-expressing cells crawling in confinement, but still did not observe cytoplasmic microtubules (**Figure 4B**).

**Figure 4:**
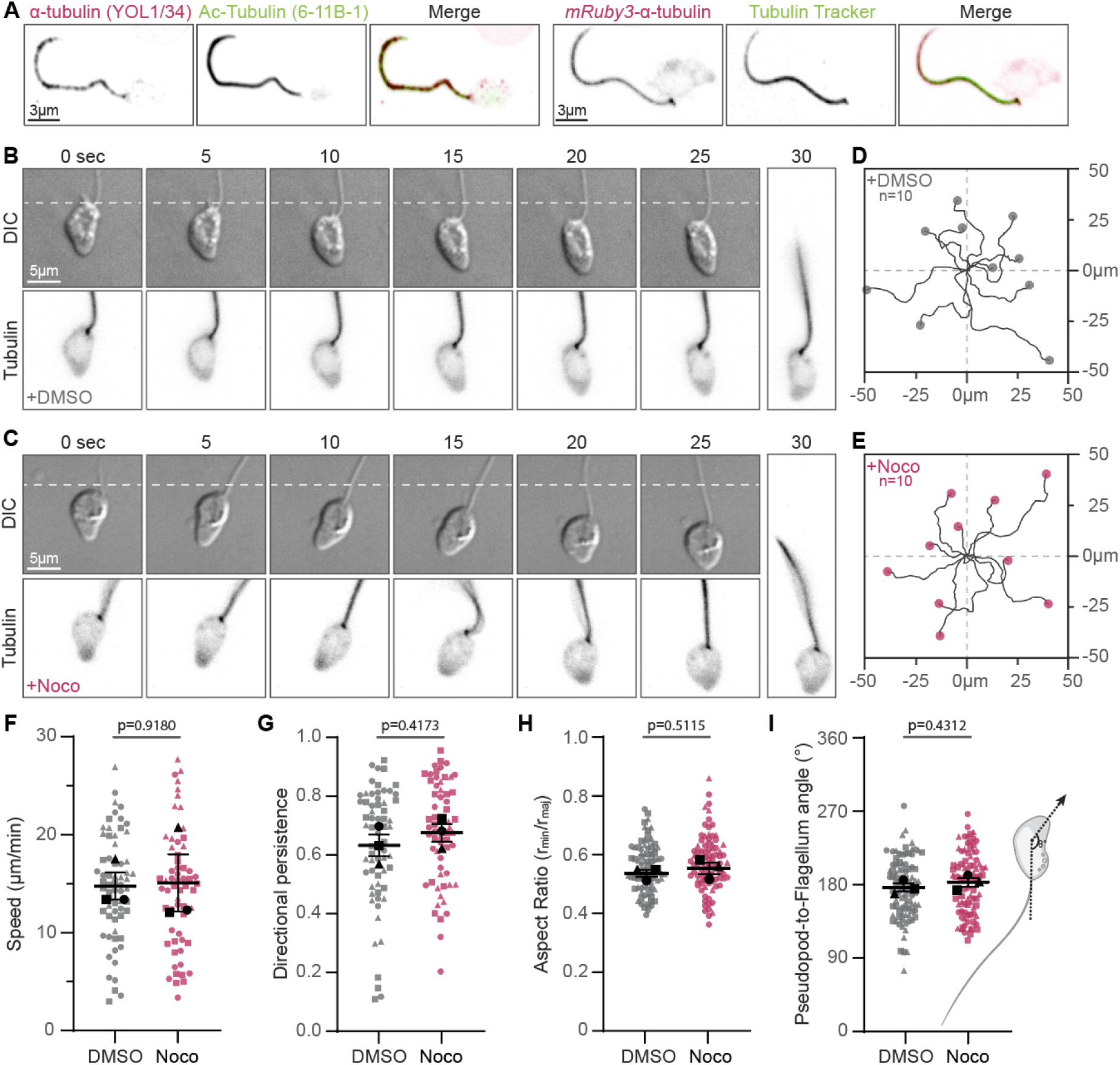
*Bd* zoospores crawl persistently without detectable cytoplasmic microtubule networks. **(A)** Zoospores immobilized on Conconavalin A-coated glass surface then fixed and stained with different tubulin markers. (Left) Wild type zoospores immunostained for α-tubulin YOL1/34 (pink) and acetylated-α-tubulin 6-11B-1 (green) (Right) Zoospores expressing mRuby3-α-tubulin (pink) stained with Tubulin Tracker deep red (green). **(B, C)** Time series of zoospores expressing mRuby3-α-tubulin under 2 μm confinement treated with 0.1% DMSO or 5 μg/m Nocodazole (Noco). **(D, E)** Spaghetti plots showing tracks of wild type zoospores crawling for 3 minutes after treatment with 0.1% DMSO or 5 μg/m Nocodazole. **(F)** Mean speeds of zoospores. **(G)** Directional persistence of migrating cells as defined by the ratio of euclidean distance to the total path length traveled over 3 minutes. **(H)** Aspect ratio of cells as measured by the ratio of the length of the major axis (r_major_) to the length of the minor axis (r_minor_). **(I)** Measurements of the angle of protrusion formation relative to the flagellar exit point . In all graphs, error bars represent standard error of the mean of N=3 biological replicates with n>15 zoospores per replicate; p-values were calculated by Welch’s unpaired t-tests.

Although we did not observe any obvious cytoplasmic microtubules, to rule out the possible role of cryptic microtubules in *Bd* cell polarity, we explored whether treating migrating zoospores with the microtubule depolymerizer nocodazole could alter zoospore polarity or directed migration as it has successfully been used to depolymerize microtubules in other chytrid species (Galindo *et al*., 2024; Medina *et al*., 2026). We validated the efficacy of nocodazole by treating mitotic *Bd* sporangia expressing mRuby3-α-tubulin with 5 μg/mL nocodazole and observed the depolymerization of the microtubule spindles within 5 minutes (**Figure S2; Video 6**). Having confirmed that nocodazole can rapidly depolymerize *Bd* microtubules, we treated zoospores with nocodazole or DMSO carrier control for 10 minutes then tracked their crawling motility (**Figure 4B-E; Video 7**). Nocodazole-treated cells crawled at approximately the same speed and directional persistence compared to DMSO-treated control cells (**Figure 4F and 4G**). These cells also displayed no apparent changes in cell morphology or pseudopod length as measured by the aspect ratio of cells (**Figure 4H**). Moreover, these cells maintained their flagella and we observed no difference in the angle at which the flagellum exited the cell body relative to the site of pseudopod formation (**Figure 4C and 4I**). Taken together, our inability to visualize any cytoplasmic microtubules, and the lack of an effect of a microtubule depolymerizer on *Bd* crawling motility suggest that cytoplasmic microtubule networks are irrelevant for the productive and persistent migration of *Bd* zoospores.

### Centriole loss results in aberrant polarity and crawling in *Bd* zoospores

Although cytoplasmic microtubules appear dispensable for *Bd* crawling, we wondered whether the localization of the flagellum itself at the rear of crawling cells could be involved in defining cell polarity (**Figure 1D**). Consistent with this possibility, our measurements of protrusion angles relative to the flagellar exit point show that zoospores consistently crawl with their flagellum remaining almost directly opposite to the direction of protrusion formation (**Figure 4I**). To explore the contribution of the flagellum to cell polarity and migration, we compared the crawling behaviors of normal zoospores to those that had naturally lost their flagellum during cell handling (**Figure 5A-D, Video 8**). While cells that retained their flagellum predominantly maintained a single, stable leading-edge pseudopod and migrated directionally (**Figure 5A and 5C**), cells lacking their flagellum formed multiple, transient pseudopods and made little forward progress (**Figure 5B, 5D and 5E**). To quantify the effect that loss of flagella has on sustained directional migration, we calculated their directional autocorrelation, with faster decay indicating less persistent movement. Cells that lost their flagella showed significantly decreased directional persistence over time compared to cells that retained their flagella (**Figure 5F**) (Gorelik and Gautreau, 2014). This reduction in persistence may be, in part, due to the alternating extension of pseudopods on opposite sides of the cell, causing the cell’s center of mass to shift back and forth with little net movement. Consistent with this idea, only half of the observed cells displayed a net displacement greater than 10 µm (approximately 2 cell body lengths) over the course of 3 minutes (**Figure 5G**). These cells also moved at much slower average speed (7.2 ± 0.6 µm/min) compared to zoospores with a flagellum (16.3 ± 0.4 µm/min, **Figure 5H**). The impact of flagellar loss on cell migration, however, was not universal: we routinely observed a minor subset of cells without flagella that were still able to crawl directionally at speeds topping 10 µm/min (**Figure 5H**).

**Figure 5:**
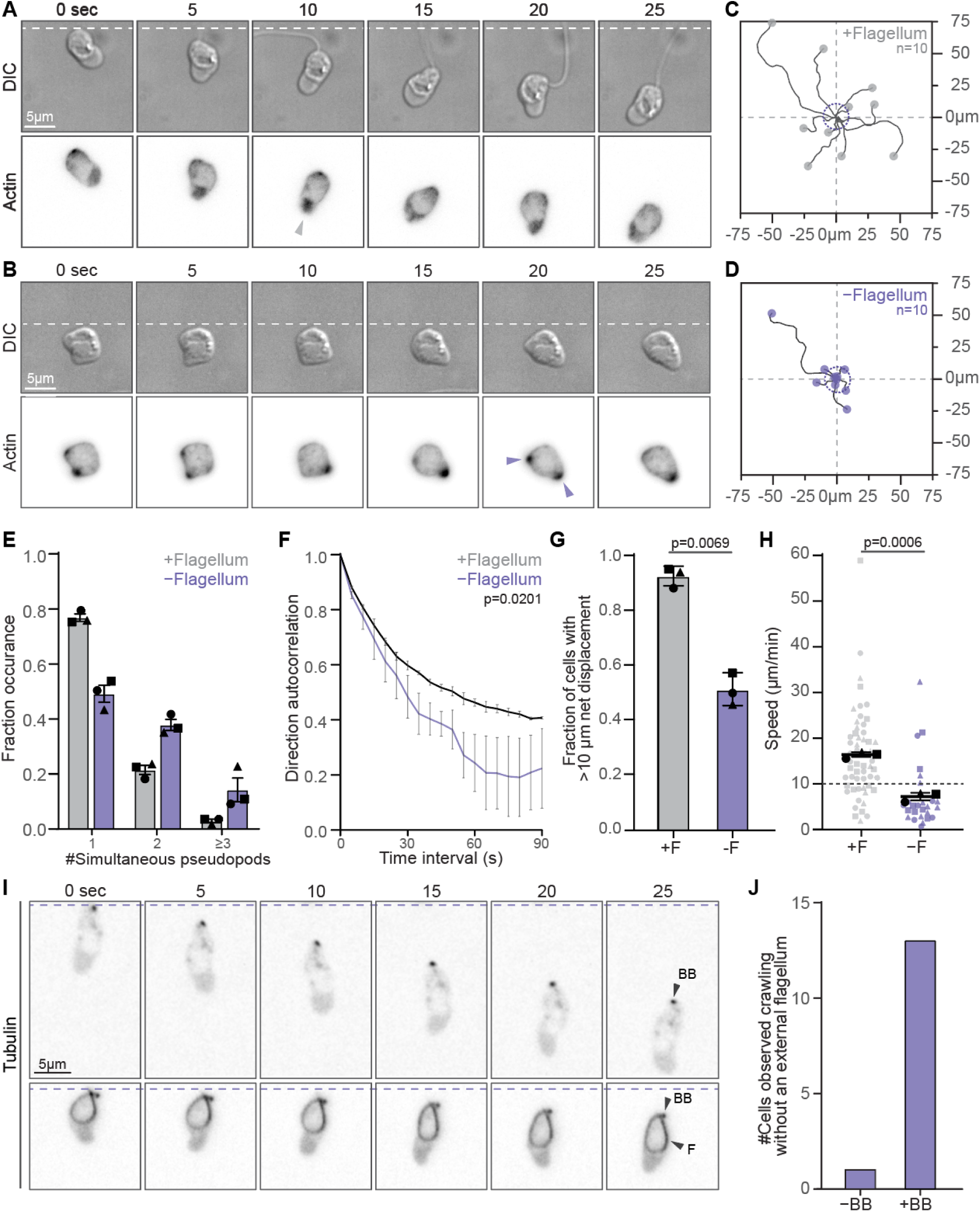
Loss of the flagellar apparatus and basal body results in aberrant polarity and loss of persistent motility. (A, **B)** Time series of zoospores expressing LifeAct-mRuby3 under 2 μm confinement either with a flagellum or without a flagellum visible in DIC. Arrows highlight the single actin-filled pseudopod front in a cell with a flagellum and multiple actin-filled pseudopods in a cell without a flagellum. **(C, D)** Spaghetti plots showing tracks of wild type zoospores either with a flagellum or without a flagellum crawling for 3 minutes. The dotted circle represents net displacement of 10 μm. **(E)** Over the course of a 3 minute video with frames acquired every 5 sections, the fraction of the total number of frames cells were observed to have simultaneously formed 1, 2 or ≥3 visible pseudopods. **(F)** Directional autocorrelation of cells with or without flagella imaged every 5 seconds over 3 minutes, p-value was calculated by Mann-Whitney ANOVA. **(G)** Fraction of cells that migrated beyond a 10 μm radius from their starting location after 3 minutes. **(H)** Mean crawling speed of zoospores with or without a flagellum in confinement. **(I)** Time series of zoospores without an external flagellum expressing mRuby3-α-tubulin. (Top) Example of a zoospore crawling with a basal body (BB). (Bottom) Example of a zoospore crawling with internalized flagellar apparatus, including the basal body (BB) and flagellar axoneme (F). **(J)** Number of cells without an external flagellum observed to crawl with or without a basal body (BB). Data of zoospores with a flagellum are the same as control data shown in Figure 2. In all graphs, error bars represent standard error of the mean of N=3 biological replicates with n>7 zoospores per replicate; in panels G and H, p-values were calculated by paired t-tests.

Because of the pronounced effect of flagellar loss on crawling of the majority of *Bd* zoospores, we wondered if the few cells that crawl despite losing their flagella might have retained a remnant of the flagellar apparatus. Eukaryotic flagella are typically anchored to the cell body through the basal body, a specialized type of microtubule organizing center (Yubuki and Leander, 2013; Long *et al*., 2025). Considering that microtubule organizing centers are often implicated in polarity of both migrating and non-migrating cells (Sameshima *et al*., 1988; Zhang and Wang, 2017), we hypothesized that basal bodies could be important for maintaining *Bd* zoospore polarity, and their maintenance after flagellar loss could explain the subset of cells that could still undergo directional migration after flagellar loss. To test this idea, we stained for microtubules in fixed zoospores with and without flagella and found loss of the flagellum was typically associated with loss of the basal body; however, a fraction of cells still retained their basal bodies after shearing the flagellum (**Figures S3A and S3B**). To determine if there was an association of productive migration with retention of the basal body, we searched for basal bodies in migrating cells expressing fluorescently labeled α-tubulin (**Figure 5I, Video 9**). Among cells that crawled without a flagellum visible in DIC, we observed two predominant patterns of α-tubulin organization: 1) a singular punctum at the rear of the cell, where the basal body would be if the flagellum was otherwise still attached, and 2) a complete flagellar apparatus wound inside the cell body, also oriented with the basal body at the rear of the crawling cell. To confirm that α-tubulin puncta we saw were basal bodies, we expressed a fluorescently tagged basal body marker (SAS6-mClover3) and again observed retention of the basal body at the rear of crawling cells lacking flagella (**Figure S3C**) (Nakazawa *et al*., 2007). In total, 13 out of 14 SAS6-mClover3 and mRuby3-α-tubulin expressing cells that crawled productively without a flagellum retained their basal body (**Figure 5J**). Overall, these data suggest that retention of the flagellar apparatus, particularly the basal body, is critical for stable morphology, polarity and productive migration of crawling *Bd* zoospores.

## DISCUSSION

When placed in confinement, *Bd* zoospores rapidly transition from flagellar-based swimming to amoeboid crawling. This crawling relies on dynamic leading edge pseudopods while the flagellum remains quiescent at the back of the cell. We show that, like in animal cells and amoebae, *Bd* crawling relies on the Arp2/3 complex to nucleate dense branched actin pseudopods and myosin II to bind and contract the actin cortex which facilitates actin retrograde flow. We also show that, although not the primary form of motility, *Bd* can form dynamic membrane blebs, extending the known phylogenetic distribution of blebbing to the fungal lineage. Finally, we show that stable polarity and productive migration of *Bd* zoospores is tightly associated with retention of the centriole in the rear edge of the cell, revealing that productive crawling motility in this cell type relies on machinery also used for swimming.

In addition to shedding light on basic mechanisms of fungal cell motility, this work has ecological relevance. *Bd* is best known as the “frog-killing fungus”, that is driving global amphibian population declines (Stuart *et al*., 2004; Crawford *et al*., 2010). Current models of *Bd* infection involve zoospores encountering hosts in aquatic environments before attaching to and infecting mucus-coated skin (Longcore *et al*., 1999; Van Rooij *et al*., 2012; Verbrugghe *et al*., 2019). While swimming motility is thought to be important for rapid long distance dispersal and host identification (Yuyama, 1972; Moss *et al*., 2008), crawling motility may facilitate adhesion and movement on host surfaces (Deacon and Saxena, 1997). Additionally, related chytrid species have been observed to use protrusions to move through gelatinous environments, such as the coating of midge eggs (Martin, 1975); *Bd* crawling may facilitate movement through layers of amphibian mucus to reach the skin surface. More generally, use of both swimming and crawling motilities by zoosporic fungi may enable escape from confinement naturally encountered in the environment, such as in silts (Powell, 1981).

Although *Bd* is the best known chytrid due to its ecological impact on amphibian diversity, chytrids are a large and diverse fungal group that occupy a broad range of ecological niches, including soils, freshwater and marine environments (Medina and Buchler, 2020; Laundon and Cunliffe, 2021). Given this ecological diversity, it is unsurprising that the motility of chytrid species have evolved and diversified (Venard *et al*., 2020; Galindo *et al*., 2024). For example, the freshwater chytrid *Rhizoclosmatium globosum* lacks the SCAR complex—a key Arp2/3 upstream regulator required for protrusions formation during crawling in animals and amoebae (Fritz-Laylin *et al*., 2017)—and has not been observed to crawl (Laundon *et al*., 2022). Similarly, zoospores of *Paraphysoderma sedebokerense*, a zoosporic parasite of microalgae, typically lack a flagellum and crawl with amoeboid-like motility (Hoffman *et al*., 2008; Strittmatter *et al*., 2016). Furthermore, chytrids are only one lineage of motile “zoosporic fungi”, all of which diversified early in fungal evolution and vary greatly in cellular structures and behaviors (James *et al*., 2006b, 2006a). While the specific mechanistic details may vary, observations of crawling zoospores in multiple lineages of zoosporic fungi (Martin, 1975; James *et al*., 2014; Karpov *et al*., 2014) provide parsimonious support that swimming and crawling motility were present in the fungal ancestor, but were lost in several fungal lineages over time. Together with our data, we show a possible mechanism the fungal ancestor may have used to integrate both modalities.

Our work with *Bd* zoospores reveals an unexpected role for flagellar machinery in establishing polarity during actomyosin-driven crawling. While considerable work has focused on understanding how diverse amoeboflagellates differentiate between swimming and crawling forms (Fulton, 1970; Diggins and Dove, 1987; Brunet *et al*., 2021), we know comparatively little about how these motility systems cooperate in cells that retain both amoeboid and flagellate characteristics, such as the holozoan *Pigoraptor* (Hehenberger *et al*., 2017; Tikhonenkov *et al*., 2020), *Trichomonas* (Kusdian *et al*., 2013; Wang *et al*., 2023) and apusomonads (Cavalier-Smith and Chao, 2010; Torruella *et al*., 2023). Such cooperation requires both structural compatibility and functional coordination between the two motility systems. Unlike other flagellates whose microtubule structures impose rigid structural constraints on cell shape that are incompatible with amoeboid crawling (Yubuki and Leander, 2013; Torruella *et al*., 2025), *Bd* zoospores lack extensive cytoplasmic microtubules which likely affords them the morphological flexibility required for crawling motility. Moreover, while *Bd* zoospores use conserved actomyosin-dependent mechanisms to generate forces required for crawling, they use their basal body/centriole as a primary source of polarity. This crosstalk could occur through overlapping regulatory pathways, crosslinking, and/or mechanical support (Dogterom and Koenderink, 2018; Deb Roy *et al*., 2026). Centrioles are known polarity markers in many crawling animal and amoeboid cells and can be organizing centers for both microtubules *and* actin (Farina *et al*., 2016), hinting at the possibility of a direct connection between actin and microtubule networks mediated by the centriole. Alternatively, the connection may be more indirect and be mediated by larger scale cell organization. *Bd* centrioles are anchored in a dense mass of ribosomes within the cell body (Berger *et al*., 2005); even without the associated axoneme, asymmetric anchoring of organelles to the centriole may orient cellular geometry and polarity (Bornens, 2008; Mahen, 2021). Whatever the precise mechanisms may be, the dependence of crawling motility of *Bd* zoospores on the flagellum and associated basal body means that the mechanisms that govern its swimming and amoeboid polarity are intertwined and we cannot understand the evolution and mechanisms of one without understanding the other.

## MATERIALS AND METHODS

### Cell culture

*Batrachochytrium dendrobatidis* parental strain JEL423 was used for all experiments as previously described in (Prostak and Fritz-Laylin, 2021). Briefly, wild type JEL423 cultures were grown at 24°C in 1% Tryptone (w/v) (Sigma, Cat#T7293) in tissue culture-treated flasks (Fisher, Cat#50-202-081) and passaged every 3 days by collecting freshly released zoospores. To harvest zoospores from liquid culture, flasks were washed three times in 1% Tryptone and incubated at 24°C for approximately 2 hours before harvesting synchronously released zoospores. Transgenic lines were grown at 24°C on 1.5% agar plates containing 1% Tryptone and 0.5 µg/mL hygromycin B (Gibco, Cat#10687010) and passaged as needed (approximately every 3 to 7 days). To harvest zoospores from solid media, agar plates were flooded with 1 mL Bonner’s salts (10.27 mM NaCl, 10.06 mM KCl, 2.7 mM CaCl2) then incubated for approximately 30 minutes at room temperature before harvesting. After harvesting and before use in all assays, zoospores were filtered with 25 mm Whatman Grade 1 filter paper (Cytiva, Cat#1001–325), centrifugated for 5 min at 2,500×g at room temperature and washed twice with Bonner’s salts (10.27 mM NaCl, 10.06 mM KCl, 2.7 mM CaCl2).

### Vector construction

Vectors pEK44 and pEK52 were synthesized by Twist Bioscience (South San Francisco). Vectors pSB5 and pSB6 were synthesized by GeneScript (New Jersey). Sequences of all constructs were verified by whole-plasmid sequencing (SNPsaurus LLC).

### Genetic transformations of Batrachochytrium dendrobatids

The protocol for the transient expression of proteins from exogenous DNA in *Batrachochytrium dendrobatidis* was performed as described in (Kalinka *et al*., 2024) with the exception that after electroporation, cells were recovered in 1% (w/v) Tryptone supplemented with 1:200 Penicillin-Streptomycin (Sigma-Aldrich, Cat#P0781) to mitigate potential contamination.

The protocol for stable homology-mediated transformation of *Batrachochytrium dendrobatidis* was performed as described in (Brody *et al*., 2025), including electroporation and isolation of stable transformants. Prior to transformation, pSB6 was linearized with restriction enzyme AgeI-HF (New England Biolabs, Cat#R3552) and pEK44 was linearized with restriction enzyme XhoI (New England Biolabs, Cat#R0146).

### Protein extraction and immunoblot analysis

Protein extraction and immunoblot analysis were performed as described in (Brody *et al*., 2025) on transgenic zoospores to confirm expression of fluorescent fusion proteins (**Figure S4A-C**). 10 μg total protein lysate was loaded from zoospores expressing LifeAct-mRuby3 and 40 μg total protein lysate was loaded from zoospores expressing mRuby3-α-tubulin and zoospores expressing Myosin II-mRuby3. Blotting was performed using 1:1,000 anti-TagRFP primary antibody (ThermoFisher Scientific, Cat#R10367) and 1:10,000 HRP-conjugated anti-Rabbit IgG secondary antibody (ThermoFisher Scientific, Cat#G-21234).

### DNA isolation

Transformed zoospores were harvested from one well grown plate, centrifugated for 5 min at 2,500×g at room temperature and washed once with Bonner’s salts. Cells were then lysed in 50 μL 20 mM NaOH (Research Products International, Cat#S24000) for 30 minutes at 90°C. Cells were then briefly vortexed and centrifuged on the table top centrifuge, and the supernatant was then transferred to a new tube. The lysates was then mixed 1:1 with room temperature Hieff NGS™ DNA Selection Beads (Yeasen, Cat#12601ES03). The mixture was briefly vortexed and left to incubate for 5 minutes at room temperature. The tube was placed on a magnetic rack until the solution was clear and the supernatant was removed. The beads were then washed twice with 200 μL 80% ethanol on the magnetic rack and let sit to dry, approximately 3-5 minutes. The magnetic beads were then incubated with 15 μL of molecular biology grade water(Corning, Cat#46-000-CM) for 5 minutes, placed on the magnetic rack, and the supernatant containing the DNA was transferred to a new tube.

### PCR Genotyping

Isolated clones were screened for transgene integration into target loci by PCR using primers pairs specific to transgene insertion (**Figure S4E and F**). Primers were designed to amplify sequences upstream and downstream of plasmid homology arm sequences (**Table 1**). Genomic insertion of plasmid DNA was confirmed by expected amplicon size after DNA gel electrophoresis.

**Table 1:**
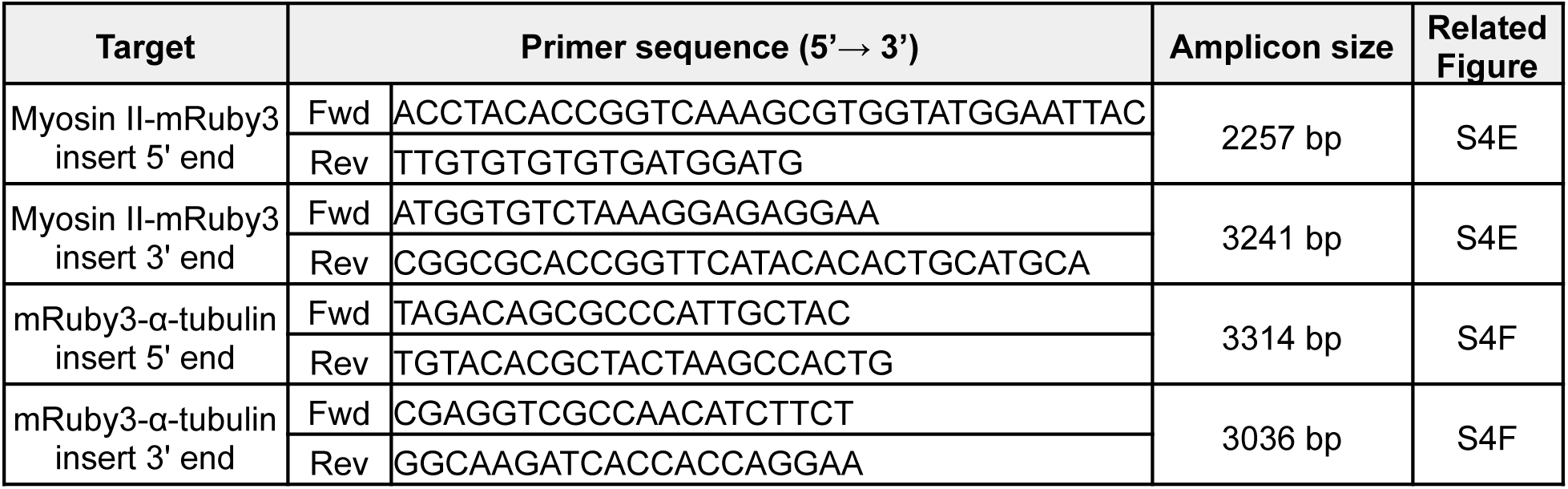
Primers used in PCR screening of transformants.

### Cell fixation and staining

To prepare the imaging plates, 100 μL per well of 1 mg/mL Concanavalin A (Sigma, Cat#C2010) was added to a 96-well plates (MatriPlate, Cat#MGB096-1-2-LG-L), incubated at room temperature for 20 minutes then washed 3 times with Bonner’s salts.

Zoospores were resuspended in Bonner’s salts and adhered for 5 min to 96-well plates (MatriPlate, Cat#MGB096-1-2-LG-L) coated with 0.5 mg/mL Concanavalin A (Sigma, Cat#C2010), fixed in 4% PFA and 50 mM sodium cacodylate, pH 7.2 at 4°C for 20 min, then washed with PEM buffer (100 mM PIPES, pH 6.9, 1 mM EGTA, 0.1 mM MgSO4). Cells were then permeabilized and stained with a combination of 66 nM Alexa Fluor 488 Phalloidin (Thermo Fisher, Cat#A12379), 66 nM Alexa Fluor 568 Phalloidin (Thermo Fisher, Cat#A12380), 1 μM Tubulin Tracker Deep Red (Thermo Fisher, Cat#T34077) or 1 μg/ml DAPI (4′,6-diamidino-2-phenylindole; Thermo Fisher, Cat#D1306) in 0.1% Triton X-100 PEM buffer for 20 min at room temperature. Cells were then washed again with PEM buffer before imaging.

### Immunofluorescence

WT zoospores were resuspended in Bonner’s salts and adhered for 5 min to 96-well plates coated with 0.5 mg/mL Concanavalin A. Cells were then fixed with pre-chilled 100% methanol for 10 minutes at -20°C. Cells were then washed with PBS-BT (1X PBS, 3% BSA, 0.1% Triton-X 100, 0.02% sodium azide) and blocked in PBS-BT for 1 hour at room temperature, then incubated with different primary antibodies in varying dilutions of PBS-BT overnight at 4°C: 1:250 anti-alpha Tubulin YOL1/34 (Thermo Fisher, Cat#MA1-80189), 1:250 anti-acetyl-alpha tubulin 6-11B-1 (Millipore Sigma, Cat#MABT868), and 1:100 anti-centrin 20H5 (Millipore Sigma, Cat#04-1624). Cells were then washed again with PBS-BT and incubated with secondary antibodies all diluted 1:500 in PBS-BT 1 hour at room temperature: Alexa Fluor 488 Goat anti-Rat IgG Highly Cross-Adsorbed (Thermo Fisher, Cat#A-11006), Alexa Fluor 488 Goat anti-Mouse IgG Highly Cross-Adsorbed (Thermo Fisher, Cat#A-11001), and Alexa Fluor 555 Goat anti-Mouse IgG Highly Cross-Adsorbed (Thermo Fisher, Cat#A-21424). Finally, cells were washed with PBS before imaging.

### Ghost cytoskeleton staining

For ghosting experiments (**Figure 3B**), zoospores were resuspended in 100 μL Bonner’s salts and adhered for 10 min to 96-well plates coated with 0.5 mg/mL Concanavalin A. They were then slowly treated with 100 μL of a 2X lysis buffer consisting of P buffer (10 mM PIPES, 10 mM EGTA, 1 mM MgCl2, 50 mM KCl, 1 mM DTT, pH 7.6) supplemented with 0.02% Triton X-100, 1X Halt™ Protease Inhibitor Cocktail (Thermo Fisher, Cat#78430) and 132 nM Alexa Fluor 488 Phalloidin. Cells were imaged 15 seconds before lysis and 3 min after addition of lysis buffer.

### Dynamic cell confiner crawling assays

A one-well dynamic cell confiner including an Elveflow Vacuum Pressure Generator, AF1 DUAL-Vacuum Pressure Controller, suction cups and 2 μm confinement slides were purchased from 4Dcell (Montreuil, France). Suction cups and confinement slides were incubated in Bonner’s salts for at least 30 min before use—in assays with inhibitor treatments, media was supplemented with small molecule inhibitors at concentrations equal to cell treatment. Synchronized zoospores were harvested as described above and resuspended in Bonner’s salts to a concentration of ∼5x10e6 cells/mL. 100 μL of cells were then seeded into a single well of a 6-well glass bottom plate (Cellvis, Cat#P06-1.5H-N) and allowed to settle for 10 min before gradually applying confinement by following manufacturer’s instructions–gradually decreasing the pressure from −2 kPa to −10 kPa with the vacuum controller.

Where described, cells were incubated for 10 min before imaging with either DMSO carrier control or pharmacological inhibitors: 1 µM Latrunculin B (Millipore, Cat#4280201MG), 100 μM CK-666 (Sigma, Cat#182515), 100 μM *para*-amino-Blebbistatin (Cayman chemical, Cat#22699), or 5 μg/mL (3.319 µM) Nocodazole (Sigma-Aldrich, Cat#M1404).

### Microscopy

Live imaging of crawling cells was acquired with a Nikon Ti2-E inverted microscope equipped with a CFI Plan Apochromat Plan Apo λ D 100× 1.45 NA oil objective and sCMOS 4mp camera PCO Panda (**Figures 1B, 1E, 2A-C, 3D, S3C**) or Photometrics Prime 95B camera (**Figures 3C, 4B-C, 5A-B, S1C**) controlled through NIS-Elements software (Nikon). Images were acquired using Differential Interference Contrast (DIC) and epifluorescence microscopy with LED excitation light at 460 nm to visualize mClover3 and 550 nm to visualize mRuby3.

Imaging of fixed cells (**Figures 1A, 3A, 4A, S1A, S3A, S3B and S4D**), sporangia (**Figure S2**) and ghosting assays (**Figure 3B**) was acquired with a Nikon Ti2-E inverted microscope, equipped with a CFI Plan Apochromat Plan Apo λ D 100× 1.45 NA oil objective, a CSU-W1 Confocal Scanner (Yokogawa), prime BSI Express camera, a Lumencor ZIVA Light Engine light source for fluorescence, controlled through NIS-Elements AR (Advanced Research) software (Nikon). Excitation lasers were 405, 488, 577 and 639 nm. For z-stack imaging of zoospores, we acquired single-plane images with 0.2 µm steps, except for figure **Figure S1A** which was acquired with 0.1 µm steps. All imaging was performed at room temperature.

### Image analysis and quantification

All image processing and analysis was performed in ImageJ (Schindelin *et al*., 2012). Images shown in **Figures 1A**, **S1A and S3A** were deconvolved with ImageJ plugin DeconvolutionLab2 (Sage *et al*., 2017) Richardson-Lucy algorithm with 10 iterations and artificial point spread functions generated for each wavelength (405, 488, 577 and 610 nm) using a Born and Wolf 3D optical model in the ImageJ plugin PSF Generator (Kirshner *et al*., 2013).

The paths of crawling cells were tracked manually in ImageJ, each cell was tracked for 3 minutes with sampling every 5 seconds. These tracks were used to calculate average velocity and directional persistence for each cell over the whole 3 minute period. Graphs for spaghetti plots and directional autocorrelation were generated as outlined in (Gorelik and Gautreau, 2014). For cell shape analysis, one frame per crawling cell was selected at random then manually outlined. Aspect ratio of cells was calculated in ImageJ as the ratio of major to minor axis of an ellipse fit to the cell outline.

To measure cell height, zoospores were imaged as 0.1 µm step z-stacks, ImageJ was then used to generate orthogonal XZ and YZ views. Cell body height was measured at the distance between maximal fluorescence peaks of the actin cortex in the z-axis. Pseudopod height was measured as the full width half maximum (FWHM) of the z-axis taken through the center of the pseudopod. Both the example image and the measured values in **Figure S1A and B** were then adjusted for spherical aberration in the z-axis using median focal shift correction factor of 0.827, calculated as described in (Diel *et al*., 2020) assuming a refractive index of 1.333 for a water like sample.

## DATA, MATERIALS, and SOFTWARE AVAILABILITY

Strains generated in this manuscript are available for request from the CZEUM repository (https://czeum.herb.lsa.umich.edu). Plasmids are available through addgene (https://www.addgene.org/plasmids/articles/28278468/). Raw image data and tables of reported values are available from the corresponding author upon request.

## ACKNOWLEDGEMENTS

We thank Patrick Oakes and Alexia Callier for providing thoughtful discussion and feedback on this work. This work was primarily supported by a grant from the National Science Foundation (IOS-2143464) to L.K.F.-L. who is a Fellow of the Canadian Institute for Advanced Research and an investigator of the Howard Hughes Medical Institute.

---

**Figure S1:**
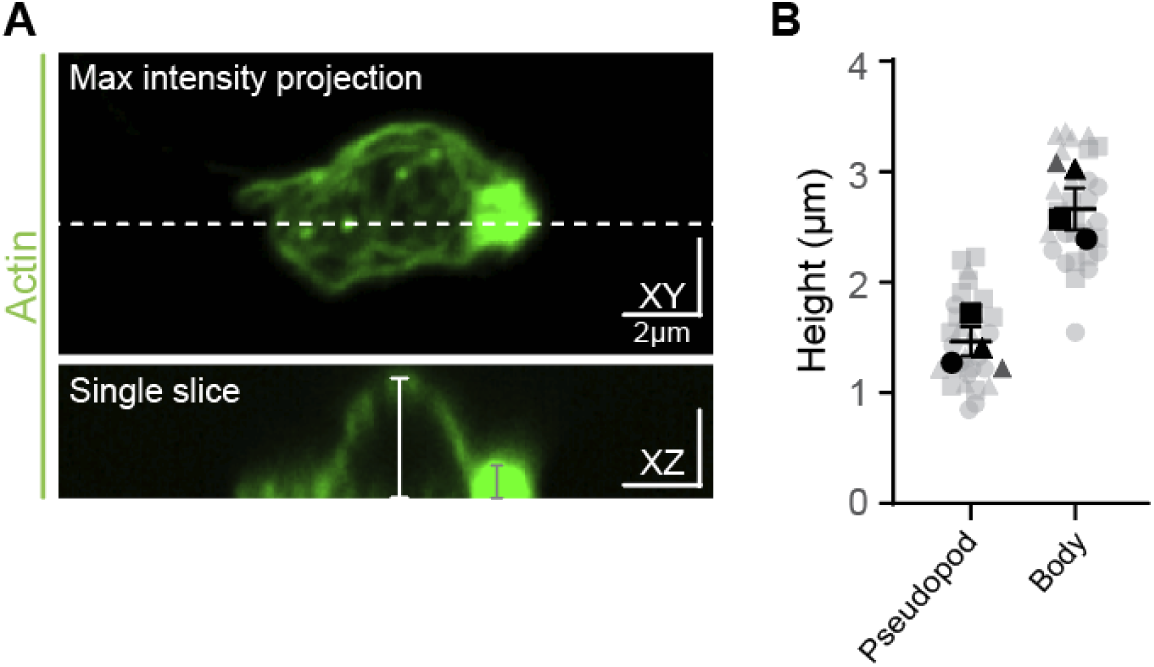
Bd zoospores form thick actin-filled pseudopods. **(A)** Bd zoospores immobilized on Conconavalin A-coated glass surface, fixed and stained for actin (phalloidin, green) shown as maximum intensity projection and XZ orthogonal view. **(B)** Maximal cell body and pseudopod heights of unconfined Bd zoospores. The dark gray data points represent the measured values for the example image on the left.

**Figure S2:**
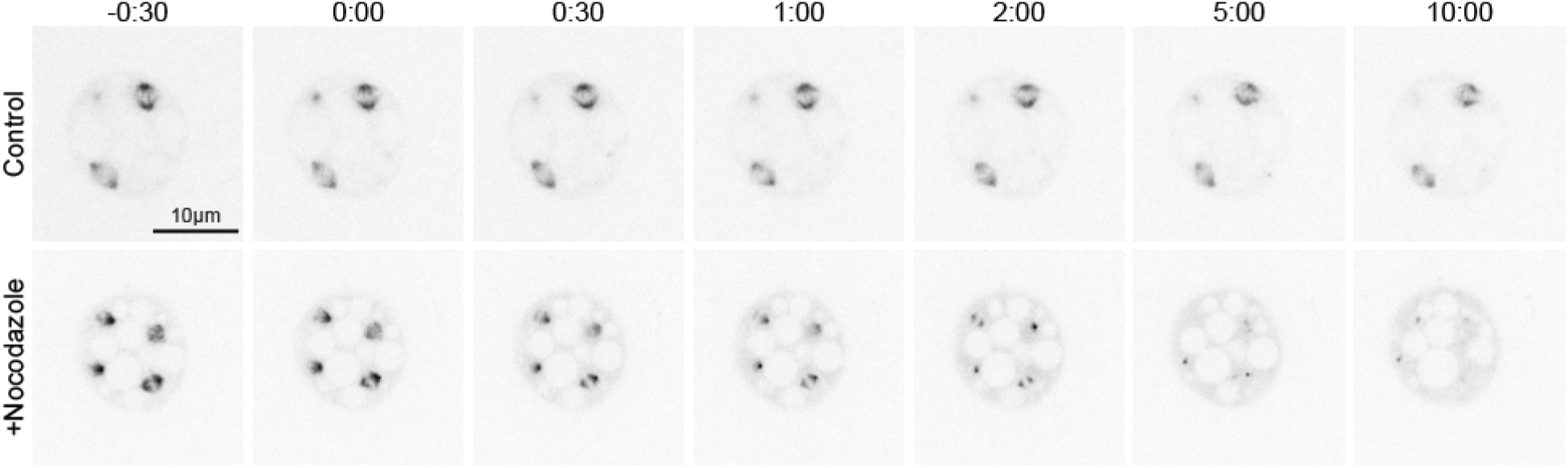
*Bd* microtubule networks are sensitive to nocodazole treatment. *Bd* sporangia expressing mRuby3-α-tubulin undergoing mitosis were treated with 5 μg/m Nocodazole resulting in the depolymerization of the microtubule-based spindles.

**Figure S3:**
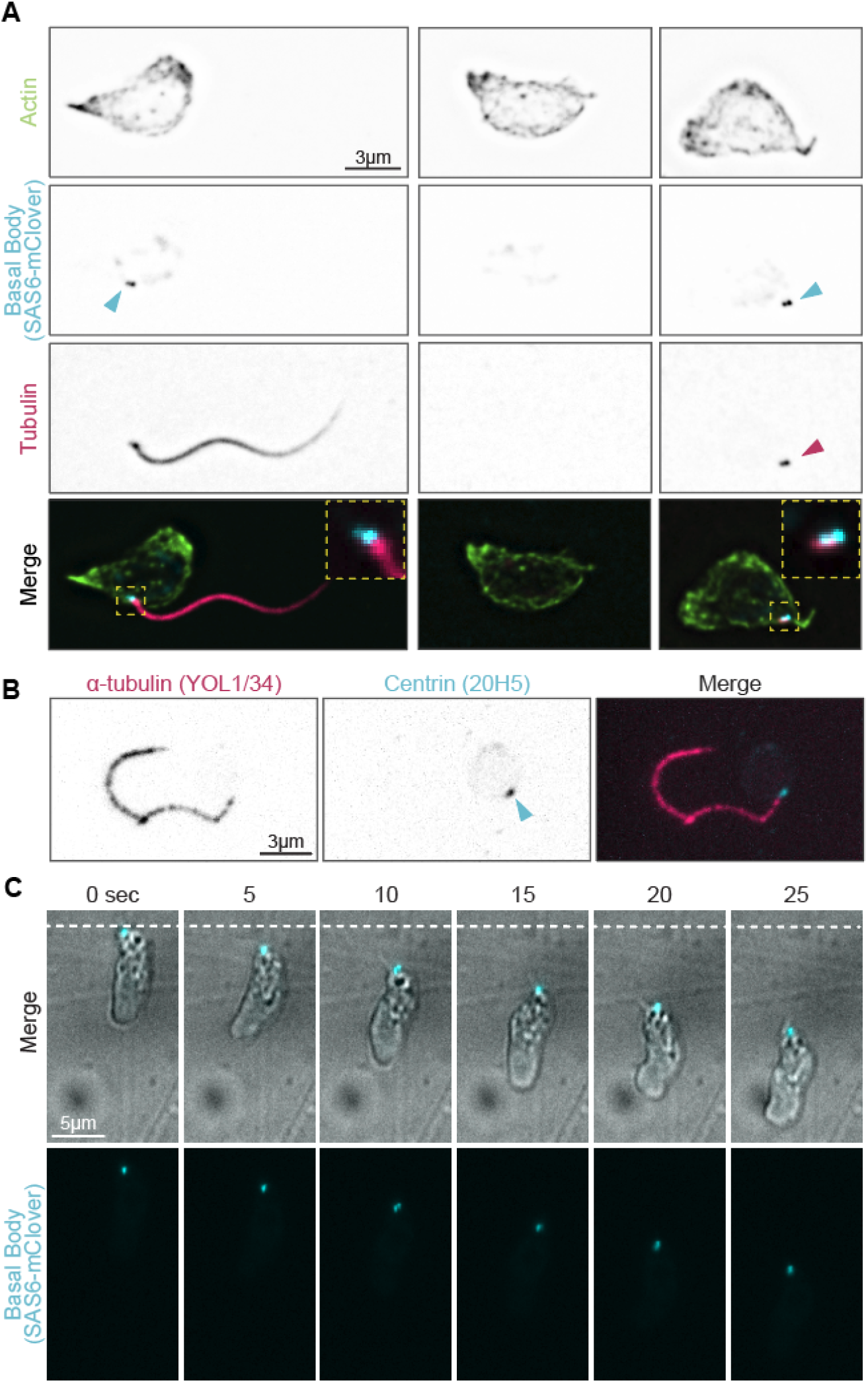
*Bd* flagella are anchored to the cell body through the basal body. **(A)** Zoospores expressing the basal body marker SAS6-mClover3 (cyan) immobilized on Conconavalin A-coated glass surface, fixed and stained for tubulin (tubulin tracker, pink) and actin (phalloidin, green). Loss of the flagellum is often but not always associated with loss of the basal body. Insets show only tubulin and basal body merge. **(B)** Immunofluorescence of WT zoospore showing α-tubulin YOL1/34 (pink) and centrin 20H5 (cyan). **(C)** Time series of a zoospore expressing SAS6-mClover3 (cyan) crawling productively without a flagellum.

**Figure S4:**
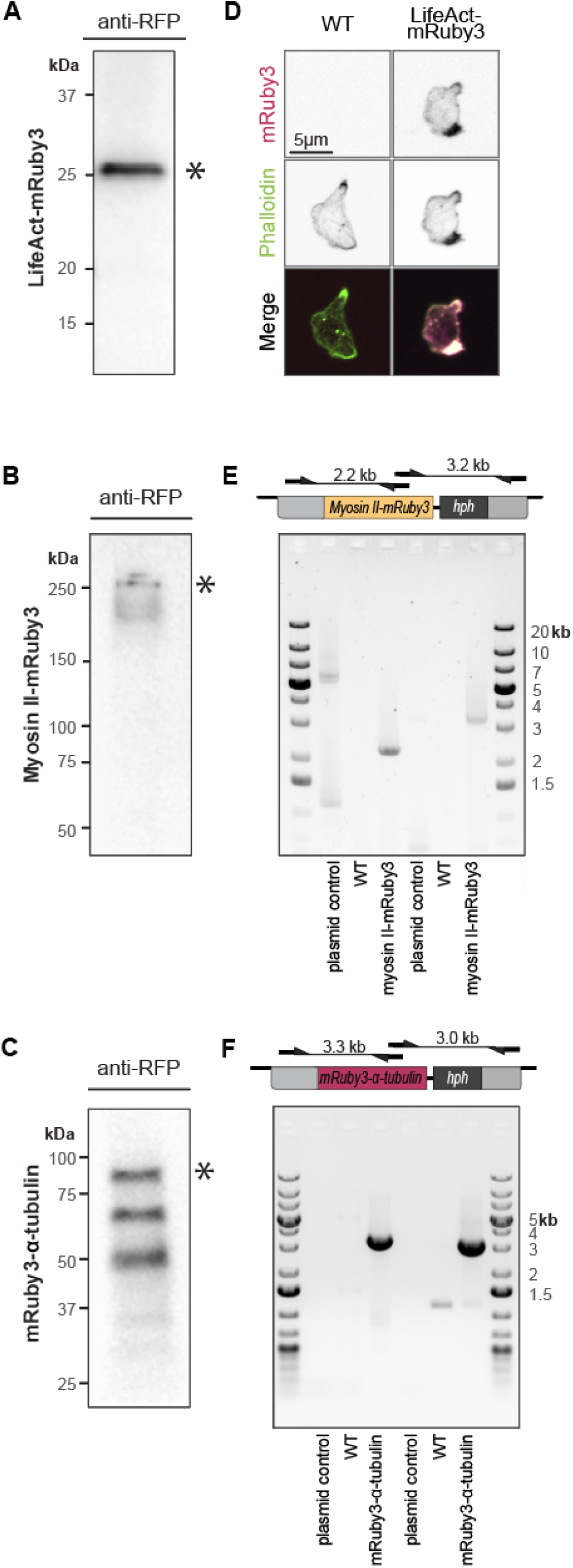
Confirmation of transgenic lines used in this study. **(A-C)** Immunoblot analysis of LifeAct-mRuby3, Myosin II-mRuby3, and mRuby3-α-tubulin expression in transformed cells with anti-mRuby3 antibodies. Star denotes expected band size for fusion proteins. **(D)** WT zoospores and zoospores expressing LifeAct-mRuby3 (pink) stained for polymerized actin with phalloidin (green). Only transformed cells show red fluorescence signal co-localizing with phalloidin. **(E-F)** Diagrams above DNA gels show primer binding locations and expected amplicon sizes of different primer pairs specific to the transformed locus. DNA gel electrophoresis confirms locus specific integration of plasmid expression cassettes into transformed cell lines (WT = wild type, plasmid control = circular plasmid used to transform).

## VIDEO LEGENDS

**Video 1: *Bd* zoospores transition from swimming to crawling motility when confined.** Confined zoospores stop swimming and will instead quickly form protrusions and begin to crawl. Time is displayed in minutes:seconds.

**Video 2: *Bd* zoospores treated with LatB stop forming protrusions.** Video of zoospores under 2 μm confinement, treated with 0.2% DMSO carrier control or 1 μM LatB. This video corresponds with the timelapses shown in **Figures 1E** as well as additional examples. Time is displayed in minutes:seconds.

**Video 3: *Bd* zoospore crawling motility requires both Arp2/3-nucleated branched actin networks and myosin II contractility.** Video of zoospores expressing LifeAct-mRuby3 under 2 μm confinement, treated with control, 100 μM CK-666 or 100 μM *para*-amino-Blebbistatin. This video corresponds with the timelapses shown in **Figure 2A-C** as well as additional examples. Time is displayed in minutes:seconds.

**Video 4: *Bd* zoospore forming membrane blebs.** Video of zoospore expressing LifeAct-mRuby3 treated with CK666 forming dynamic membrane blebs. Arrows highlight some examples of blebs where the actin cortex has delaminated from the cell membrane then repolymerized.

**Video 5: *Bd* myosin II localization to the actin cytoskeleton and pseudopod during cell crawling.** Video of zoospores expressing Myosin II-mRuby3 in confinement with or without blebbistatin treatment. This video corresponds with the timelapses shown in **Figure 3C** as well as additional examples. Time is displayed in minutes:seconds.

**Video 6: *Bd* microtubule networks are sensitive to nocodazole treatment.** Treatment of mRuby3-α-tubulin-expressing cells undergoing mitosis with 5 μg/mL Nocodazole results in the depolymerization of the microtubule spindles within 5 minutes. This video corresponds with the timelapses shown in **Figure S2** as well as additional examples. Time is displayed in minutes:seconds.

**Video 7: Nocodazole treatment of zoospores does not affect flagellar architecture or crawling motility.** Video of zoospores expressing mRuby3-α-tubulin treated with control or nocodazole for 10 minutes prior to confinement. This video corresponds with the timelapses shown in **Figures 4B-C** as well as additional examples. Time is displayed in minutes:seconds.

**Video 8: Cells without a flagellum form multiple simultaneous actin-filled pseudopods.** Zoospores expressing LifeAct-mRuby3 under 2 μm confinement either with a flagellum or without a flagellum visible in DIC. This video corresponds with the timelapses shown in **Figures 5A-B** as well as additional examples. Time is displayed in minutes:seconds.

**Video 9: Retention of the basal body is important for productive crawling of Bd zoospores.** Video of zoospores expressing mRuby3-α-tubulin without an external flagellum. This video corresponds with the timelapses shown in **Figure 5I** as well as additional examples. Time is displayed in minutes:seconds.

